# BiLuC: Nanobody–NanoLuc Probes Convert Bimolecular Fluorescence Complementation into a Quantitative, High-Throughput BRET Readout

**DOI:** 10.64898/2026.12.17.774768

**Authors:** Santiago Javier Bonn Garcia, Lina Afflerbach, Daniel Hilger, Hannes Schihada

**Affiliations:** Department of Pharmacy, Institute of Pharmaceutical Chemistry, Marburg University, Germany

**Keywords:** Bimolecular fluorescence complementation, BRET, biosensor, nanobody, NanoLuc, fluorescent protein, heterotrimeric G protein

## Abstract

Bimolecular fluorescence complementation (BiFC) with split fluorescent proteins (spFPs) is widely used to visualize protein-protein interactions (PPIs) in living cells. However, quantitative detection by fluorescence intensity measurements can be challenging, particularly when low complementation levels yield signals barely distinguishable from cellular autofluorescence. To overcome these technical limitations, we developed a bioluminescence resonance energy transfer (BRET)-based intracellular biosensor, BiLuC, that repurposes existing BiFC systems for a quantitative, high-throughput-compatible readout. BiLuC combines the GFP-binding nanobodies LaG16 and GFP-enhancer with the bright luciferase NanoLuc. While GFP-enhancer improves the fluorescent properties of the reconstituted FP, LaG16 and GFP-enhancer cooperatively bring NanoLuc into close proximity with the complemented FP, enabling its detection through BRET. Because unassembled fragments lack a functional BRET acceptor, the probe selectively reports complemented FP abundance in living cells. Using BiFC of split Venus-tagged Gβ and Gγ subunits of heterotrimeric G proteins as a model system, we show that BiLuC detects complemented Venus under conditions where conventional fluorescence measurements fail to distinguish the signal from background. Furthermore, the probe provides a titratable response and excellent assay performance (Z′ = 0.90). Importantly, BiLuC requires no modification of existing BiFC constructs, enabling their adaptation for sensitive, scalable, plate reader-based measurements that complement microscopy-dependent BiFC assays.

---

Protein-protein interactions play a fundamental role in cellular biology and signal transduction. Various technologies have been established to monitor the encounters of two proteins, among which bimolecular fluorescence complementation (BiFC) represents a highly versatile approach suitable for measurements in living cells (1,2). BiFC depends on the complementation of fluorescent protein fragments upon the interaction of labeled proteins of interest and is detected through fluorescence intensity measurements. Two decades of adoption of BiFC in basic research have given rise to a large library of validated BiFC constructs (2–5).

Although BiFC represents a powerful and widely used tool, reliably quantifying the abundance of complemented fluorescent proteins (FPs) remains challenging. This is because fluorescence measurements can be limited by low complementation efficiency, delayed chromophore maturation, and cellular autofluorescence, particularly when complemented FPs are present at low abundance (1,6). Additionally, microscopy-based fluorescence imaging offers only low data throughput. A high-throughput amenable method that detects complemented FPs even at low abundance in living cells would be highly valuable, particularly for protein-protein interaction systems of high combinatorial diversity, such as the Gβγ dimer of heterotrimeric G proteins (5,7).

In humans, four conventional Gβ (Gβ_1–4_) and twelve Gγ subunits can form up to 48 distinct heterodimers, which differ in their assembly efficiency and signaling properties (5,7,8). BiFC within the Gβγ-system has been widely employed to study G protein-coupled receptor (GPCR)-induced G protein activation in cells. These Gβγ-BiFC modules are based on split complementary fragments of the yellow fluorescent protein Venus fused to the N-termini of Gβ and Gγ (9,10). Upon fragment complementation in the obligate Gβγ dimers, Venus serves as a fluorescent reporter in fluorescence imaging or as a bioluminescence resonance energy transfer (BRET) acceptor in plate reader assays (11,12). Paired with BRET donor-labeled GPCRs or engineered GPCR kinases (GRKs), split Venus-based Gβγ dimers have proven valuable sensors to investigate GPCR-induced G protein activation (13). However, comparisons of Gβγ function across the Gβγ combinatorial space can be confounded by distinct expression levels and dimerization tendencies of the individual subunits if these are not equalized by experimental design. Determining how much Gβγ dimer has actually formed – the prerequisite for comparing Gβγ subunit combinations on a common scale – therefore requires a sensitive readout of complemented FP abundance irrespective of the conformational state of the system. For stable protein-protein interactions such as Gβγ dimerization, fluorescence-based quantification of BiFC is primarily limited by autofluorescence and light scattering rather than by the kinetics of FP maturation (14,15). We therefore hypothesized that a BRET-based system combining the reconstituted FP with a bright BRET donor could provide a more sensitive and scalable readout.

Two independently established toolsets suggest a route to such a donor. First, single-domain antibodies (nanobodies) raised against GFP, among them LaG16 and the GFP-Enhancer, bind members of the GFP family with high affinity at distinct epitopes (16,17). Because these epitopes are distributed across the assembled GFP β-barrel, binding requires a correctly folded fluorescent protein (18). Second, NanoLuc is a bright luciferase and a validated BRET donor whose emission overlaps the excitation spectrum of complemented Venus (19,20). BRET between complemented Venus and such a GFP-Enhancer-LaG16-NanoLuc fusion protein addresses the limitations outlined above. Because no excitation light is applied, interference with cellular autofluorescence is avoided. Additionally, targeting NanoLuc to the complemented Venus-Gβγ dimer through the nanobodies’ affinities for the FP not only provides a universal concept for other complemented Venus fusion proteins, but is also expected to enable consistent comparisons across different Gβγ combinations.

In the present work, we initially sought to quantify Gβγ dimer abundance using established split Venus-Gβγ constructs but detected no increase in fluorescence intensity over empty vector controls, despite robust BRET responses of these constructs in pharmacological assays. To overcome the limitations of fluorescence intensity-based quantifications of complemented FPs, we designed BiLuC (BiFC Luminescence Capture), a GFP-Enhancer-LaG16-NanoLuc fusion protein that enables sensitive detection of complemented fluorescent proteins through BRET. Using split Venus-tagged Gβγ dimers as a model system, we demonstrate that BiLuC enables concentration-dependent quantification of complemented Venus with excellent assay performance in microplate-based measurements. Importantly, the approach requires no modification of existing BiFC constructs, providing a scalable strategy for quantifying protein complementation in living cells.

## Experimental Section

### Reagents

Furimazine was purchased from Promega. Histamine was purchased from Sigma Aldrich. Cell culture media (DMEM, HBSS, DPBS, FBS, penicillin/streptomycin, L-glutamine, Trypsin-EDTA and OptiMEM) were from Capricorn. All cloning reagents, except for oligonucleotides, were from NEB. Oligonucleotides were obtained from IDT. Cell culture flasks, white 96 well plates, black 96 well plates were from Greiner Bio-One.

### Plasmid and molecular cloning

The plasmid containing the GFP-enhancer-(GGGGS)_4_-LaG16-Nluc (BiLuC), Gα_q_-Nluc, and HiBiT-H_1_R were synthesized and subcloned into pcDNA3.1(+) by Genscript. Plasmids encoding Venus(NT)-Gβ_1_-Venus(CT)-Gγ_4-5_ were synthesized and subcloned by Twist Bioscience. Plasmids encoding separate Gβ and Gγ sequences were kindly provided by Lukas Grätz (Regensburg, Germany). Plasmid encoding Arrestin3-mCherry was kindly provided by Moritz Bühnemann (Marburg, Germany). The remaining Venus(NT)-Gβ_1-4_-Venus(CT)-Gγ_1-13_ constructs were cloned by replacing the Gβ and Gγ sequence fragments using Gibson assembly, restriction enzymes and T4 DNA ligase. All plasmids were confirmed by sequencing by Microsynth.

### Cell culture

HEK-293A cells were from Thermo Fisher (cat# R70507). The cells were grown in Dulbecco’s modified Eagle’s medium (DMEM) supplemented with 2 mM glutamine, 10% fetal calf serum, streptomycin (0.1 mg/mL), and penicillin (100 U/mL) at 37 °C with 5% CO_2_. Absence of mycoplasma contamination was routinely confirmed by PCR.

### Transient transfection and plating

Resuspended cells (300,000 cells/mL) were transfected in suspension with a total of 1 μg DNA/mL cell suspension using PEI (1 mg/ml stock solution; 3 μL PEI solution per μg DNA). The exact DNA ratios for co-expression of different proteins are stated in the respective methods sections. Cells mixed with the transfection reagents were seeded onto white 96-well plates (100 μL cell suspension / well) and grown for 48 h at 37 °C with 5% CO_2_. White plates were used for BRET- and luminescence-based measurements, black plates for fluorescence experiments.

### Fluorescence-based measurements in intact cells

HEK-293A cells were transfected with 50% split Venus-Gβγ and 50% pcDNA3.1(+). 48 hours post-transfection, intact cells were washed with 120 μL/well HBSS and then 80 μL/well HBSS was added. Fluorescence intensity measurements were recorded in a ClarioStar Plus with the following settings λ(excitation): 497-15 nm; λ(emission): 540-20 nm; dichroic filter: 517.2 nm; number of flashes per data point: 100.

### BRET-measurements in intact cells

To assess the suitability of split Venus-Gβγ as a BRET acceptor for NanoLuc, HEK-293A cells were transfected with 25% HiBiT-H_1_R, 25% Gα_q_-Nluc, and 50% of split Venus-Gβγ plasmid. For bystander-BRET experiments HEK-293A cells were transfected with 25% NanoLuc, 25% pcDNA, and 50% split Venus-Gβγ. For experiments with BiLuC and different split Venus-Gβγ combinations, 25% BiLuC, 25% pcDNA, and 50% split Venus-Gβγ plasmid was transfected into HEK-293A cells. For titration experiments, split Venus-Gβ_1_γ_2_ or Arrestin3-mCherry was transfected at 1% and from 5% to 50%, in 5% increments with 10, 25, or 50% BiLuC; pcDNA was used to add up to 100%. For Z-Factor determination 50% of split Venus-Gβ_1_γ_2_ or 50 % pcDNA was co-transfected with 25% BiLuC and 25% pcDNA. 48 hours post-transfection, cells were washed with 120 μl/well HBSS and then incubated with 80 μl/well of a 1/1000 dilution of furimazine. Experiments requiring agonist addition were incubated with 72 μl/well. For the G protein dissociation experiments, BRET was recorded for 6 consecutive reads before a final concentration of 100 μM histamine or vehicle control were added manually, followed by additional BRET reads. For all other BRET-based experiments, BRET was recorded as an end-point measurement. All experiments were performed using a PheraStar FSX plate reader with the following settings: λ(donor emission): 450-80 nm; λ(acceptor emission): 535-30 nm; integration time: 0.3 seconds.

### Quantification and statistical analysis

BRET was defined as acceptor emission over donor emission. For kinetic measurements all baseline BRET values prior to compound addition were averaged to obtain BRET_basal_. Raw ΔBRET at any given time point t were calculated as follows: raw ΔBRET_t_ = ((BRET_t_-BRET_basal_)/BRET_basal_)*100. The average raw ΔBRET_t_ of all vehicle-treated technical replicates were calculated for any given time point t. These values were subtracted from all raw ΔBRET_t_ to obtain corrected ΔBRET_t_ values (named only “ΔBRET” in figure axes for simplicity) for each test condition. The peak ΔBRET is reported for each measured Gβγ-pair. For quantification of complemented FP, BRET with BiLuC was recorded as a single end-point measurement and is reported as BRET ratio (acceptor/donor). Fluorescence intensities were normalized to the mean of empty vector (pcDNA3.1) condition. The Z′-factor was calculated as Z′ = 1 − 3(σ_pos + σ_neg)/|μ_pos − μ_neg| with positive (BiLuC + split Venus-Gβ_1_γ_2_) and negative (BiLuC + pcDNA) control wells, with 48 wells each. Each condition was compared against the empty vector condition in a one-way ANOVA followed by Dunnett’s multiple comparison test (α = 0.05).

### BiLuC model generation

The complemented Venus was modelled using AlphaFold Server (AlphaFold 3, model version AlphaFold-beta-20231127) (21) by submitting Venus(NT) (residues 1–155) and Venus(CT) (residues 156–239) as two separate protein chains. The top-ranked model had a global mean pLDTT of 92.2 and an ipTM of 0.93 for the Venus(NT)-Venus(CT) interface and pTM = 0.91. Only the complemented Venus was taken from this prediction; the nanobody poses shown in Fig. 3A were obtained by superimposing the GFP moieties of 3K1K and 6LR7 onto the modelled barrel, and NanoLuc was taken from PDB: 7SNS.

### Sequence Alignment and interface conservation

Amino Acid sequences of 32 fluorescent proteins were retrieved from FPbase (22). The GFPuv sequence was taken from the PDB: 6LR7 (23). Sequences were aligned with Clustal Omega using default parameters (24). Nanobody-Venus interaction interface was defined on the crystal structures GFP-enhancer (PDB: 3K1K) and LaG16 (PDB: 6LR7) as all heavy atoms within 4Å of each other, yielding 18 and 15 positions respectively. Proteins were grouped into five classes according to the set of interface positions they conserve.

## Results and Discussion

To assess the performance of different assays to quantify the abundance of complemented FPs in living cells, we chose the G protein heterodimer Gβγ as a test system. Gβ and Gγ form obligate dimers, which, in the inactive state, couple to GDP-bound, inactive Gα subunits. Upon G protein activation, for instance mediated by agonist-bound GPCRs, Gα exchanges GDP with GTP, leading either to its dissociation from Gβγ or to a conformational rearrangement of the heterotrimer (9,12). The stability of the Gβγ dimers combined with previous reports revealing distinct expression and dimerization tendencies of Gβ-Gγ combinations (7,8), renders this protein pair a highly suitable test system for the quantification of BiFC.

First, we attempted to quantify FP complementation of the different split Venus-Gβγ dimers by measuring fluorescence intensity in a 96-well plate format (**Fig. 1A**). For this purpose, Gβ and Gγ subunits were N-terminally tagged with complementary fragments of split Venus (Venus(NT), comprising amino acids 1-155, fused to Gγ; Venus(CT), comprising amino acids 156-239, fused to Gβ), as described in previous studies (9,11,12). Both subunits were encoded on a single plasmid separated by a T2A self-cleavage peptide sequence (25,26). We co-transfected these bicistronic expression plasmids into HEK293 cells and seeded the cells onto black 96-well microtiter plates. Forty-eight hours after transfection, we quantified the fluorescence intensity using a multimode plate reader. These measurements failed to distinguish any of the conditions from the empty pcDNA control due to a low signal-to-noise ratio (**Fig. 1B**). This contrasts with the robust BRET responses observed for 46 of the 48 split Venus-Gβγ dimers in a pharmacological, cell-based BRET assay, which quantifies Gα_q_-Nluc– split Venus-Gβγ dissociation upon activation of the co-transfected Gα_q_-coupled histamine H_1_ receptor (H_1_R; **Fig. 1C, D**) (13,27).

**Figure 1:**
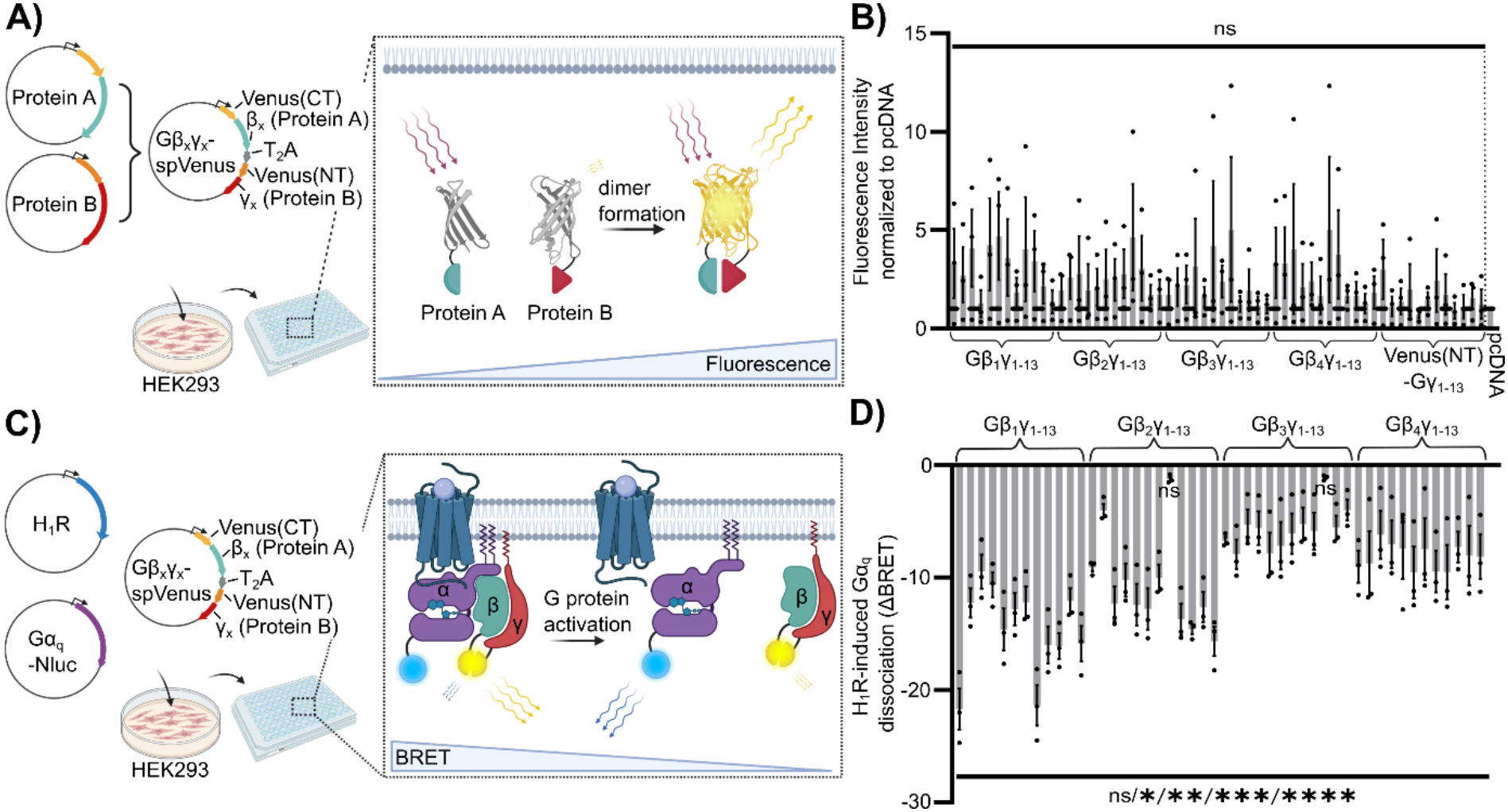
Complemented Venus can act as an acceptor in G protein dissociation BRET assays but cannot be detected in a fluorescence-based quantification readout. **A)** Scheme of the fluorescence-based approach to quantify FP complementation. Plasmids containing the split FP are transfected into HEK293A cells. FPs are then excited with their corresponding wavelength, and the emission wavelength is then measured. Created in BioRender. Bonn Garcia, S. J. (2027) https://BioRender.com/5vv71eb. **B)** Fluorescence intensity data of the 48 split Venus-Gβγ dimers with the neg. ctrl of the Gγ_1-5, 7-13_-Venus(NT) normalized to the pcDNA condition. All 60 conditions were statistically analysed against pcDNA by one-way ANOVA followed by Dunnett’s multiple comparison. **C)** Scheme of the G protein dissociation assay in which split Venus-Gbg dimers serve as a BRET acceptor of NanoLuc fused to Ga. Created in BioRender. Bonn garcia, S. J. (2027) https://BioRender.com/uq04val. **D)** H_1_R-dependent, vehicle-corrected BRET changes induced by 100 μM histamine in HEK293A cells, transiently transfected with Gα_q_-Nluc, split Venus-Gβγ, and H_1_R. All 40 conditions in (B) were statistically analysed against vehicle control (normalized to 0) by two-way ANOVA followed by Fisher’s LSD multiple comparison. ns: p > 0.05; *: p < 0.05; **: p < 0.01; ***: p < 0.001; ****: p < 0.0001.

Based on these contrasting results, we reasoned that the absence of an increase in fluorescence intensity relative to pcDNA is a result of insufficient assay sensitivity rather than a lack of split Venus-Gβγ expression or dimer formation. Because complemented Venus can act as a sensitive BRET acceptor when paired with Gα_q_-Nluc, we hypothesized that co-expressing a cytosolic NanoLuc could function as a bystander BRET donor and report the abundance of complemented Venus (**Fig. 2A**). However, also the co-expression of cytosolic NanoLuc with the individual split Venus-Gβγ bicistronic plasmids failed to detect any significant differences, this time in BRET, between the different Gβγ dimers compared to the pcDNA condition (**Fig. 2B**).

**Figure 2:**
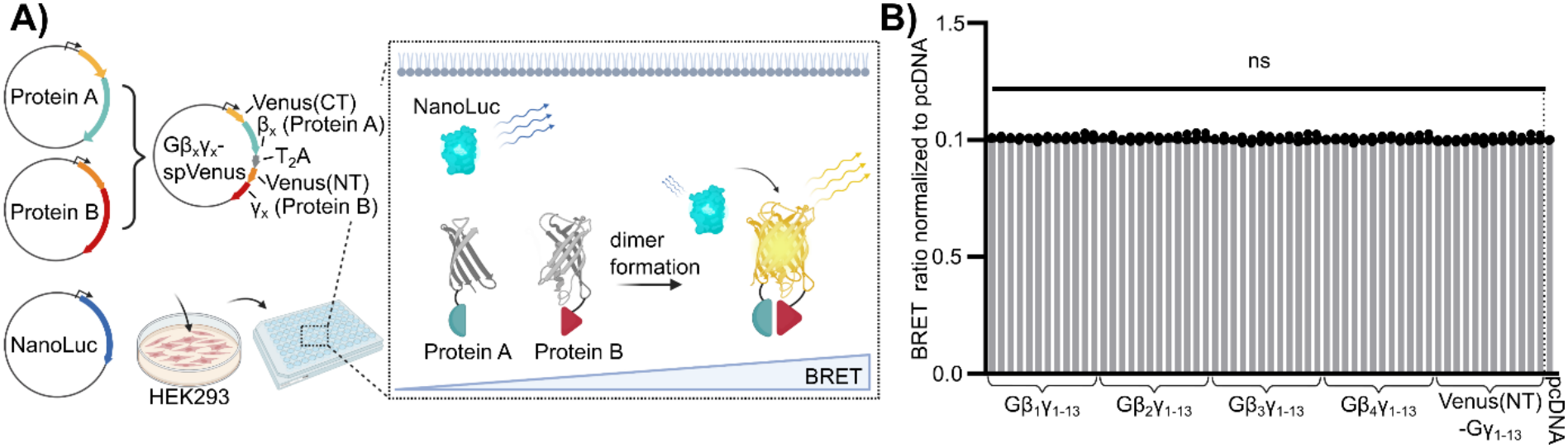
Bystander BRET failed to quantify complemented Venus levels. **A)** Scheme of bystander BRET assay. Created in BioRender. Bonn Garcia, S. J. (2027) https://BioRender.com/itsuzm7. **B)** Raw BRET values of HEK293A cells transiently transfected with a cytosolic NanoLuc and a split Venus-Gβγ plasmid containing the split FP. BRET data of the 48 split Venus-Gβγ dimers and of the negative controls of Venus(NT)-Gγ_1-13_ normalized to the pcDNA condition. All 60 conditions were statistically analyzed against pcDNA by one-way ANOVA followed by Dunnett’s multiple comparison. ns: p > 0.05.

We reasoned that stochastic co-localization of cytosolic NanoLuc and membrane-tethered split Venus-Gβγ is too rare to enable sensitive quantification of Venus BiFC and sought for a strategy to enhance the spatial proximity between NanoLuc and complemented Venus. A biosensor design, which targets NanoLuc directly to the complemented FP, could fulfil this need. The nanobodies LaG16 and GFP-Enhancer fused by a (GGGGS)_4_-linker represent a high affinity tandem that binds GFP (16–18). We hypothesized that fusing this tandem C-terminally to a flexible SGGGGTRS-linker sequence followed by NanoLuc would create a sensitive BiFC luminescent capture probe, BiLuC, that quantifies the abundance of complemented FPs through BRET. To support this hypothesis, we modelled the complemented Venus protein, with the N- (amino acids 1-155) and C-terminal fragments (amino acids 156-239) as separate chains with high local confidence using AlphaFold Server (pLDDT = 92.2; see Methods) (21). The modelled complemented Venus was then superimposed onto the GFP moieties of the PDB entries 3K1K (GFP-enhancer) and 6LR7 (LaG16) (16,18) to position both nanobodies on the reconstituted barrel. The nanobody-FP interfaces were defined as residues with at least one heavy atom within 4 Å of the respective nanobody in the crystal structures 3K1K and 6LR7 (18 and 15 residues). Superposition of their GFP moieties onto the N-terminal fragment of the modelled Venus barrel gave Cα RMSDs of 0.59 Å (over 149 and 148 residues pairs), indicating that complementation restores the native GFP fold at both epitopes. The schematic model placed the nanobodies such that 16 of 18 and 13 of 15 of their respective interface residues lie within 4 Å of the modelled barrel. The reconstituted Venus barrel therefore presents both epitopes in essentially the geometry seen in the intact protein (**Fig 3A**). This model suggests that, while the epitope of LaG16 lies almost entirely on the N-terminal fragment (14 out of 15 interface residues), the GFP-Enhancer interacts with residues presented on both fragments of the complemented FP, with 5 out of its 18 residues on the N-terminal and 13 on the C-terminal fragment. We reason that this collaborative binding mode confers selectivity of NanoLuc targeting to complemented Venus over non-complemented Venus fragments. Additionally, specificity of the BRET signal for complemented Venus is asserted because the split Venus fragments could not serve as BRET energy acceptors without complementation to the functional FP.

**Figure 3:**
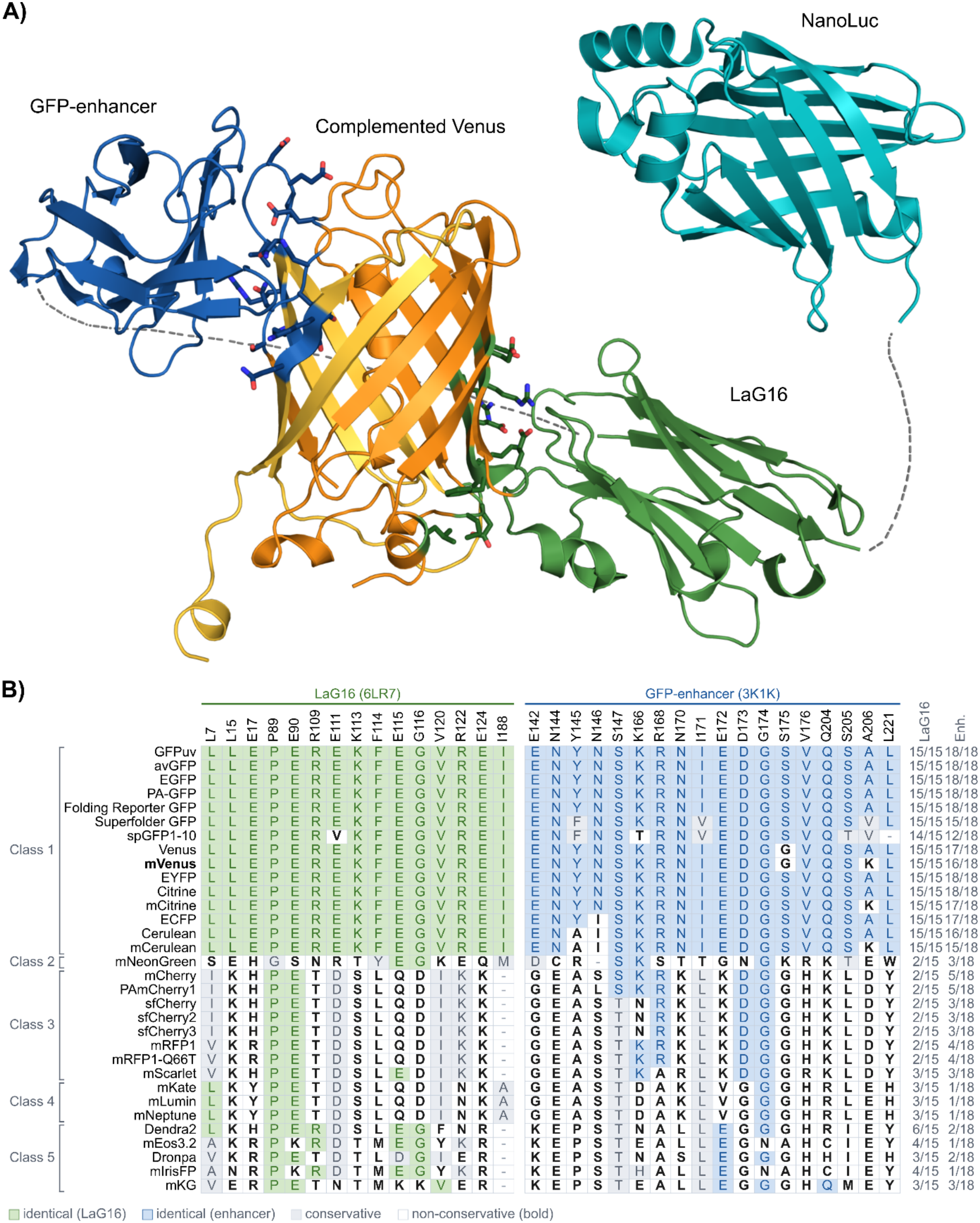
The GFP-enhancer and the LaG16 nanobodies engage Venus through conserved interaction interfaces with GFPuv. **A)** Complemented Venus modelled with AlphaFold Server superimposed onto the GFP moieties of the PDB entries 3K1K (GFP-enhancer) and 6LR7 (LaG16). NanoLuc (PDB 7SNS) and the connecting linkers are shown schematically and they were not modelled.. **B)** Interface conservation matrix of the nanobody interaction surface. Interface residues (Venus residues within 4 Å of the respective nanobody in 3K1K and 6LR7) are colored by conservation relative to the GFPuv epitope. Both epitopes are highly conserved across avGFP-derived variants but are less conserved in FPs of other lineages (class 2-5).

A sequence alignment of Venus with multiple other fluorescent proteins (24) confirmed that the binding epitopes of both nanobodies are highly conserved in many other FPs, which are commonly used as intact or split constructs in cell-based assays, including eGFP, superfolder GFP, mCitrine and mCerulean (class 1 in **Fig. 3B**). Other commonly used FPs, such as mNeonGreen (class 2), mCherry (class 3), mKate (class 4) and Dronpa (class 5) share only parts of these binding epitopes (**Fig. 3B**) (16,28), which most likely results in significantly reduced affinity of BiLuc to these FPs.

We generated BiLuC according to the design rationale described above (amino acid sequence in **Supplementary Fig. S1**) and expressed it along the individual split Venus-Gβγ dimers in HEK-293A cells (**Fig. 4A**). Here, we detected significant differences in BRET across the 48 Gβγ combinations (**Fig. 4B**). While the Gγ_2_-Venus(NT) construct, which presents only one fragment of Venus, showed no statistical difference to the pcDNA control, BRET was elevated for each of the 48 split Venus-Gβγ dimers. The assay further resolved differences in complementation between the Gβγ-dimers, suggesting that these constructs exhibit either different levels of expression or form dimers with different efficiency. Early in vitro dimerization assays based on separately translated subunits described a restricted pattern of complex formation, in which Gβ_2_ and Gβ_3_ paired with only a subset of Gγ (29). In contrast homogenous co-expression in insect cells recovered all Gβ_1-4_/Gγ combinations, including several pairs previously considered non-existent (5,7). Our data yielded BRET signals above the pcDNA control for all 48 Gβγ combinations, which agrees with the co-translational, chaperone-assisted assembly of these dimers in cellular environments (30,31). Overall, these findings indicate that BiLuC sensitively detects the BiFC in a scalable assay format.

**Figure 4:**
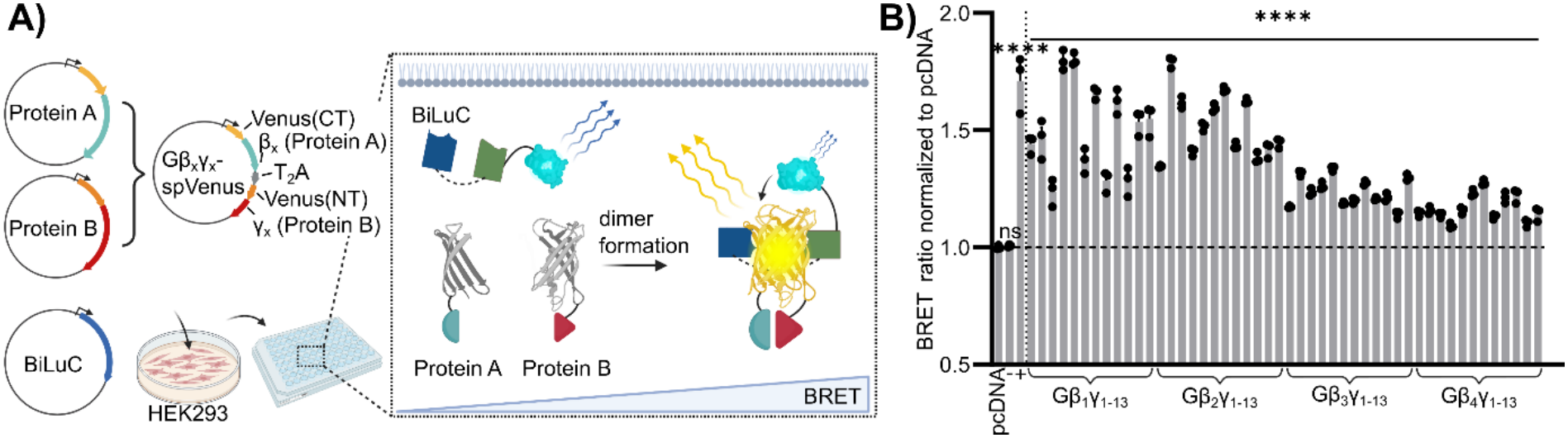
BiLuC quantifies the amount of complemented Venus for 48 different Gβγ-pairs in a 96-well plate format. **A)** Scheme of the BiLuC assay principle. Created in BioRender. Bonn Garcia, S. J. (2027) https://BioRender.com/h7bu18b. **B)** Raw BRET of HEK-293A cells transiently transfected with BiLuC and plasmids encoding 48 different split Venus-Gβγ pairs. Data are sorted by the phylogenetic classes of Gγ (color-coded in the Gγ order below the axis), alongside the positive control Venus-Gγ_2_, the negative control Venus(NT)-Gγ_2_ and an empty-vector control (pcDNA). Bars show mean ± SEM of three biological replicates. All 48 split Venus-Gβγ pairs, Venus-Gγ_2_ and Venus(NT)-Gγ_2_ were statistically analysed against pcDNA by one-way ANOVA followed by Dunnett’s multiple comparison. ns: p > 0.05; ****: p < 0.0001.

Next, we tested whether BiLuC sensitively detects subtle changes in the abundance of the same complemented split Venus-Gβγ dimer and co-transfected a constant plasmid amount of 25% BiLuC with increasing plasmid amounts of split Venus-Gβ_1_γ_2_ (**Fig. 5A**). Here, the BRET signal gradually increases with increasing plasmid amounts of split Venus-Gβ_1_γ_2_ with statistically significant differences compared to pcDNA down to 5% plasmid amount (**Fig. 5B**). Notably, the BRET signal plateaued at 40% split Venus-Gβ_1_γ_2_ plasmid. Because the dynamic range of an intermolecular BRET assay is highly sensitive to the molecular stoichiometry of the energy partners (14), we next determined which BiLuC transfection setup would yield the optimal resolution to quantify the abundance of complemented Venus. Therefore, we titrated the transfected plasmid amount of split Venus-Gβ_1_γ_2_ with a fixed plasmid amount of either 10%, 25% or 50% of BiLuC. The resulting net BRET values were then normalized to the maximum transfected split Venus-Gβ_1_γ_2_ condition to account for varying BRET levels across conditions (**Fig. 5C**). Comparing the areas under curves (AUCs) of these normalized net BRET values revealed that the 25% BiLuC condition showed the slowest saturating BRET level (**Fig. 5D**), and, henceforth, provides the highest resolution to quantify the cellular abundance of complemented Venus. BRET increased approximately linearly with BiLuC plasmid amount up to 35% (linear regression, R^2^ = 0.97) and plateaued from 40% onwards.

**Figure 5:**
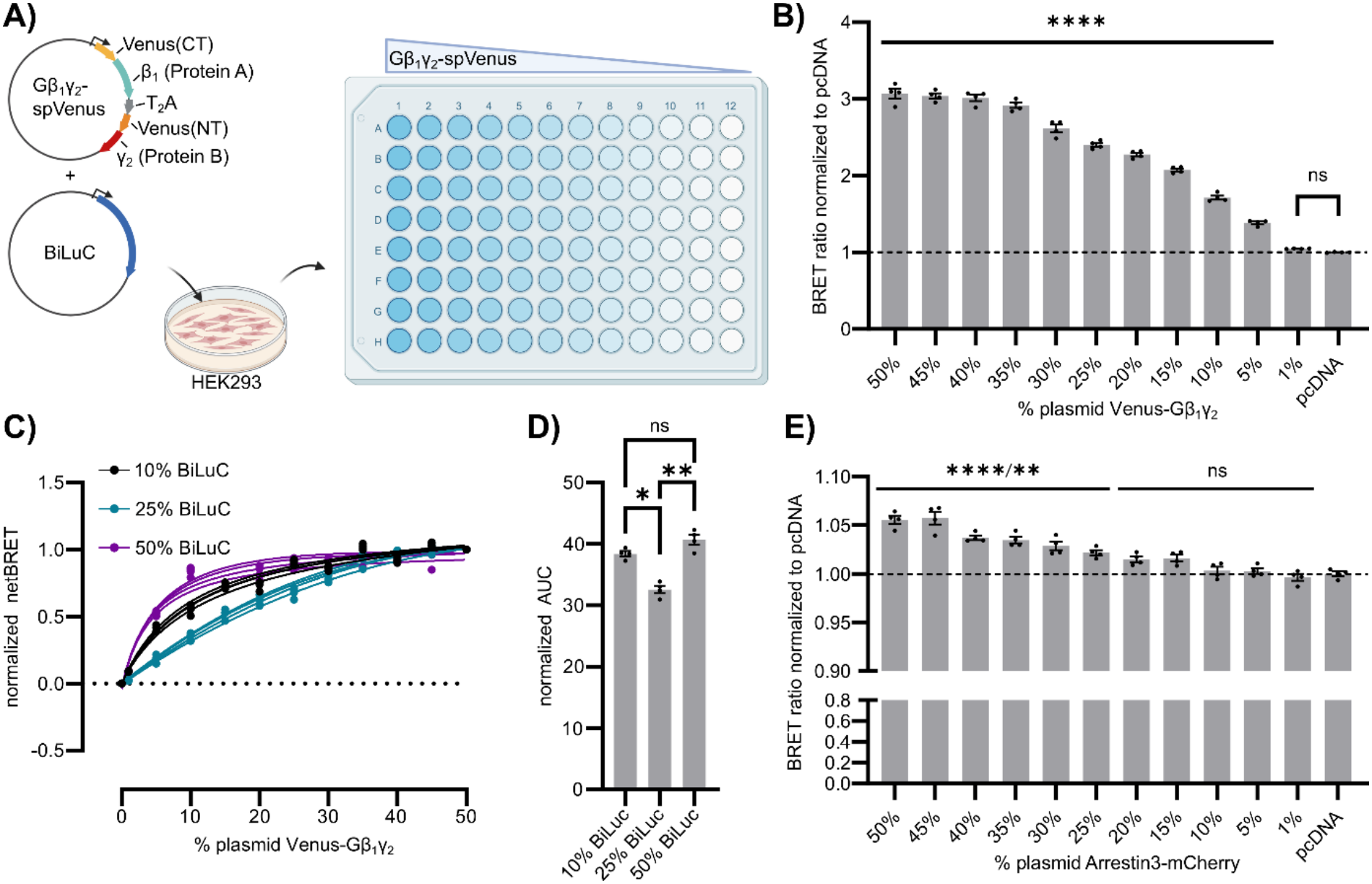
BiLuC quantifies the amount of complemented FP in a plasmid dose-dependent manner. **A)** Scheme of the BiLuc titration assay. Created in BioRender. Bonn garcia, S. J. (2027) https://BioRender.com/90z6285. **B)** BRET ratio normalized to pcDNA of HEK-293A cells transiently transfected with BiLuC and decreasing amounts (50–1% of total transfected DNA, topped up with pcDNA) of the split Venus-Gβ_1_γ_2_ construct. **C)** netBRET normalized to the 50% split Venus-Gβ_1_γ_2_ condition measured with either 10, 20 or 50% of BiLuC plasmid. **D)** AUCs of the normalized netBRET data. **E)** BRET ratio normalized to pcDNA of HEK-293A cells transiently transfected with BiLuC and decreasing amounts (50–1% of total transfected DNA, topped up with pcDNA) of the arrestin3-mCherry construct. Bars show mean ± SEM (n = 3). All conditions were statistically analysed against pcDNA by one-way ANOVA followed by Dunnett’s multiple comparison. ns: p > 0.05; **: p < 0.01; ****: p < 0.0001.

To assess the selectivity of the LaG16/GFP-enhancer tandem for different fluorescent proteins, we next combined BiLuC with increasing amounts of mCherry-labeled arrestin3. The BRET signal increased marginally with increasing plasmid amounts, reaching statistical significance compared with the pcDNA control at arrestin3-mCherry plasmid amounts of 25% and above (**Fig. 5E**). Although this gradual increase in BRET suggests that BiLuC can also report on intracellular mCherry abundance, the considerably lower BRET signal increase relative to pcDNA (5% for arrestin3-mCherry versus 200% for split Venus-Gβ_1_γ_2_) is consistent with the smaller spectral overlap between NanoLuc emission and mCherry excitation and, consequently, lower BRET efficiency. Additionally, the reduced BRET response may reflect a lower affinity of the nanobody tandem for mCherry, as suggested by our epitope alignment (**Fig. 3B**) and which could be boosted by replacing LaG16 and/or GFP-enhancer in BiLuC with mCherry-targeting nanobodies. Overall, these experiments suggest that BiLuC can also be used to quantify the levels of different (complemented) FPs in living cells.

Finally, we aimed to quantify the assay’s sensitivity and assess its suitability for high-throughput screening of FP complementation. Therefore, we determined the Z’-factor as a measure of assay quality (32) by measuring the difference in BRET between BiLuC co-transfected with pcDNA (negative control) or split Venus-Gβ_1_γ_2_ (50% plasmid transfected). Our experiments revealed Z’-factors of 0.892, 0.914, and 0.881 in three independent biological replicates (**Fig. 6A-C**), resulting in an excellent average Z’-factor of 0.90 and an inter-day coefficient of variation of less than 2% (**Fig. 6D**). These results confirm the high sensitivity, reproducibility and suitability for high-throughput screening of BiLuC to quantify BiFC in living cells.

**Figure 6:**
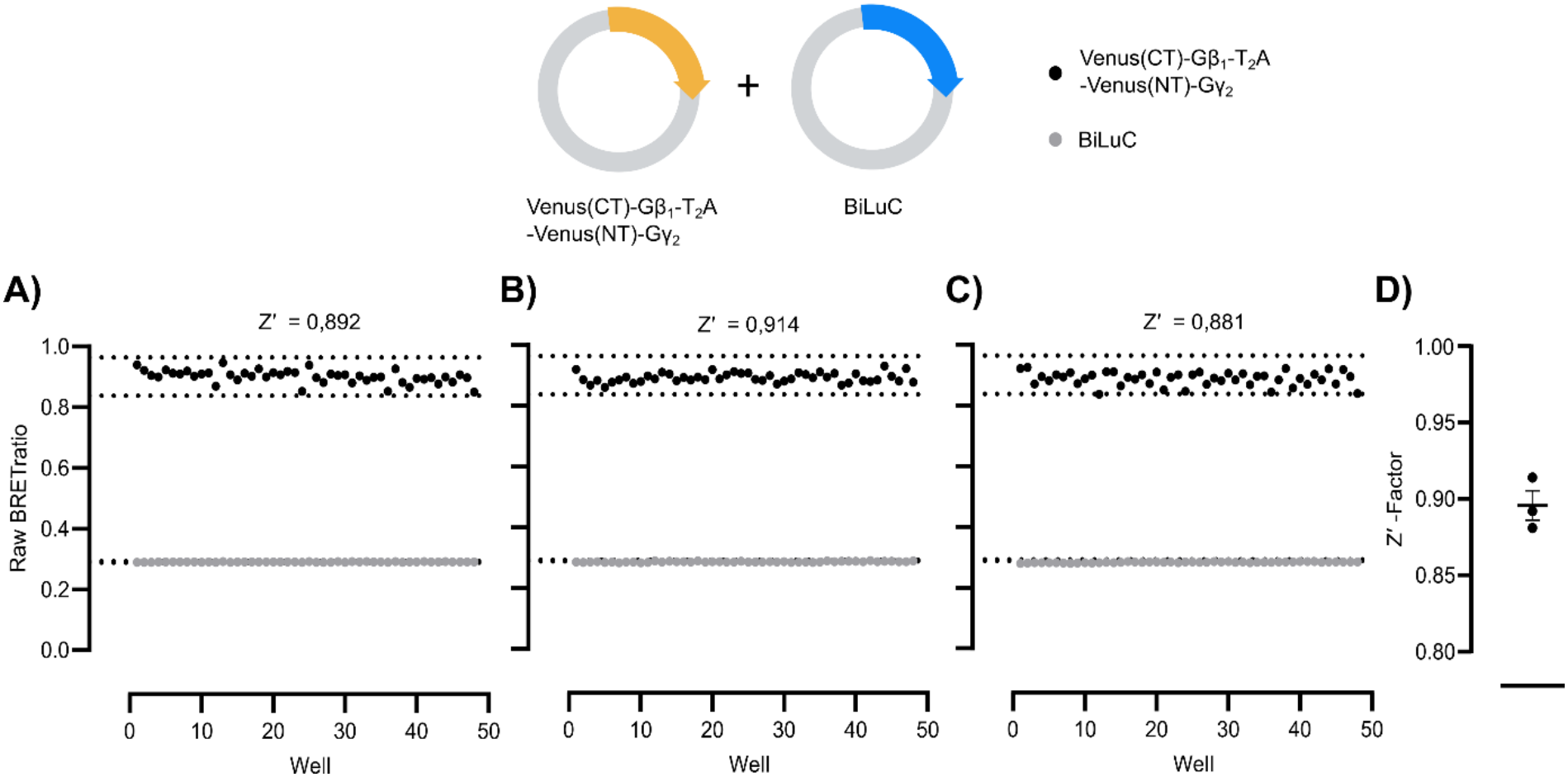
BiLuc povides a robust assay suitable for high-throughput screening. Created in BioRender. Bonn Garcia, S. J. (2027) https://BioRender.com/zwro1l7. **A-C)** Raw BRET ratios of the positive control (split Venus-Gβ_1_γ_2_, black) and negative control (pcDNA, gray), each measured over 48 wells in three independent experiments. Dotted lines indicate mean ± 3-fold s.d. of each population. **D)** Z′-factor of the three independent experiments (mean ± SD; CV = 1.9%), calculated as Z′ = 1 − 3(σ_pos + σ_neg)/|μ_pos − μ_neg|.

## Conclusions

Split fluorescent proteins are highly versatile optical tools, which can sensitively detect protein-protein interaction in living cells. However, quantifying their complementation in a high-throughput manner has remained difficult, as direct measurements of complemented FP via fluorescence often suffer from a low signal-to-noise ratio, caused by slow chromophore maturation and spontaneous self-assembly of the FP fragments (1,6,33). Complementation has therefore been quantified by time-intensive and low-throughput approaches, such as fluorescence confocal microscopy. BiLuC addresses this limitation and turns the limited fluorescence readout of complemented FP abundance into a highly sensitive and versatile BRET assay. BiLuC enables BRET measurements between a nanobody-bound complemented FP and NanoLuc, allowing for a medium-to-high throughout, scalable plate-based assay format. Bringing NanoLuc into close proximity of the complemented FP through FP-targeting nanobodies is key to facilitating resonance energy transfer and achieve a high signal-to-noise ratio, which has not been possible with untagged, cytosolic NanoLuc alone.

By design, BiLuC is selective for complemented FPs because its nanobodies clamp complemented FPs at the split fragments and this selectivity can be tailored towards desired FPs by replacing the nanobodies in this modular BiLuC biosensor. Additionally, measured BRET signals are specific for the complemented FP because chromophore formation requires complementation and BRET cannot occur with either of non-complemented FP fragments alone.

In the present study, we validated BiLuC using Gβγ pairs as a prime example for stably interacting protein-protein heterodimers, which, however, can strongly vary in stability and total expression depending on Gβ and Gγ subtype composition. Across the 48 Gβγ combinations tested, BiLuC resolves clear differences in the amount of complemented FP. These differences are consistent with the variation in dimer formation between Gβγ pairs assayed in cell lysates using co-immunoprecipitation and confocal microscopy techniques (5,7).

Notably, BiLuC cannot distinguish between preferential Gβγ dimer formation and differential dimer or subunit expression. Separating these two mechanisms would require a parallel readout, which selectively quantifies the expression of the interacting proteins independent of protein-protein interaction. Regardless of the underlying cause, the ability to resolve these differences is what fluorescence and the untagged NanoLuc approach failed to detect, and it illustrates the sensitivity gained by targeting the complemented FP directly.

Luminescence-based complementation systems, such as NanoBiT, which relies on the complementation of split NanoLuc fragments (34), offer an alternative approach to monitoring protein-protein interactions but are less amenable to resolving the subcellular localization of protein complexes in fluorescence imaging approaches. In contrast, our BiLuC-BiFC system combines the sensitivity of a luminescence-based readout with the spatial resolution afforded by fluorescence imaging. BiFC-tagged protein pairs can be screened for interactions in a sensitive, high-throughput BRET format upon co-expression with BiLuC, while the same BiFC constructs can be used in fluorescence imaging experiments to resolve the subcellular localization of the resulting protein complexes. Moreover, BiLuC can be readily integrated into existing BiFC assays employing split fluorescent proteins that retain the nanobody-targeted epitopes of GFP and Venus, requiring only the co-expression of a single additional plasmid. The reversible nature of NanoBiT complementation makes it particularly suitable for monitoring the dynamics of protein–protein interactions, whereas BiFC – and therefore also BiLuC – reports the accumulated amount of complemented FP (1). This accumulative readout is particularly advantageous to detect weak or transient interactions and to systematically compare complex formation across a large number of protein-protein combinations, such as the Gβγ pairs examined in the present study.

BiLuC provides substantial advantages over current techniques quantifying BiFC in cells but several limitations should be considered. As the BiLuC BRET donor is shared across all complemented FP molecules, it may become limiting at high acceptor levels. Limited free BRET donor levels can result in ceiling BRET levels, which might fail to report differences in high FP complementation levels across samples. Therefore, titration of the BiLuC plasmid is advisable to establish the linear working range for a given system. Furthermore, BiLuC maintains the inherent properties of BiFC: since complementation is largely irreversible, the assay reports accumulated complex rather than interaction dynamics, and transient or non-specific encounters may be trapped. Its performance with weaker or dynamically regulated interactions therefore remains to be tested.

Beyond the quantification of Gβγ dimer formation, BiLuC can be applied directly to other BiFC systems without re-cloning the existing constructs. Both nanobody epitopes are conserved across the avGFP lineage, whose spectral variants differ almost exclusively in chromophore region residues that are not surface-exposed. Moreover, establishing BiLuC variants for FPs of non-Aequorea origin would only require different nanobodies which replace LaG16 and/or GFP-enhancer, following the sensor blueprint provided by BiLuC. For the mCherry lineage, for instance, the LaM nanobodies described alongside LaG16 by Fridy et al. (16) could be used. BiLuC thus provides a sensitive high-throughput assay that complements the widespread use of BiFC by enabling scalable quantification of complemented FPs.

The excellent assay performance, reflected by high Z′-factors and low coefficients of variation, makes BiLuC particularly attractive for screening applications. Given the widespread use of BiFC in basic research, BiLuC will find applications in diverse research areas involving the interaction of different proteins, including receptor oligomerization, receptor tyrosine kinase signaling, transcription factor dimerization, enzyme complex assembly, and host-pathogen interactions (2,35,36).

## Supporting Information statement

The Supporting Information providing the BiLuC amino acid sequence is available free of charge.

## Author Contributions

S.J.B.G. and L.A. conducted experiments. S.J.B.G. and H.S. designed experiments and analyzed data. S.J.B.G. and H.S. wrote the manuscript with input from all authors. D.H. and H.S. conceived and supervised the project.

## Acknowledgments and Funding

This project has received funding from the Deutsche Forschungsgemeinschaft (DFG) under the Emmy Noether grant agreement number 542889291 (GZ: SCHI 1508/3-1).

