## Supplementary File for "BiLuC: Nanobody–NanoLuc Probes Convert Bimolecular Fluorescence Complementation into a Quantitative, High-Throughput BRET Readout"

for

*: correspondence to hannes.schihada@uni-marburg.de


### Supplementary Figure 1

#### BiLuC

MAQVQLVESGGALVQPGGSLRLSCAASGFPVNRYSMRWYRQAPGKEREWVAGMSSAGDRSSYEDSVKGRFTISR
DDARNTVYLQMNSLKPEDTAVYYCNVNVGFEYWGQGTQVTVSGGGGSGGGGSGGGGSGGGGSAQVQLVESGG
RLVQAGDSLRLSCAASGRTFSTSAMAWFRQAPGREREFVAAITWTVGNTILGDSVKGRFTISRDRAKNTVDLQMD
NLEPEDTAVYYCSARSRGYVLSVLRSVDSYDYWGQGTQVTVSSGGGGTRSVFTLEDFVGDWRQTAGYNLDQVLEQ
GGVSSLFQNLGVSVTPIQRIVLSGENGLKIDIHVIIPYEGLSGDQMGQIEKIFKVVYPVDDHHFKVILHYGTLVIDGVTP
NMIDYFGRPYEGIAVFDGKKITVTGTLWNGNKIIDERLINPDGSLLFRVTINGVTGWRLCERILV*

**Supplementary Figure 1. Amino acid sequence of BiLuC**: Amino acid sequence of GFP-enhancer-(GGGGS)4-LaG16-SGGGGTRS-NanoLuc. GFP-enhancer (green), $(GGGGS)_4$-linker (grey), LaG16 (blue), SGGGGTRS-linker (dark grey), and NanoLuc (Cyan)
